# Sex Differences in Staphylococcal Enterotoxin B-Induced Acute Respiratory Distress Syndrome

**DOI:** 10.64898/2026.12.08.771934

**Authors:** Jordan Williams, Stacey Oxendine, Shanieka Staley, Douglas Johnson, Mitzi Nagarkatti, Prakash Nagarkatti, Kiesha Wilson

**Author notes:** **Correspondence**: Dr. Kiesha Wilson.

## Abstract

Acute Respiratory Distress Syndrome (ARDS) is a severe inflammatory lung disease characterized by diffuse alveolar damage, endothelial barrier disruption, impaired gas exchange, and surfactant dysregulation. The mechanisms by which sex influences epithelial injury and surfactant homeostasis remain poorly understood. This study investigated sex-specific inflammatory, metabolic, and transcriptional responses during staphylococcal enterotoxin B (SEB)-induced ARDS. At 72 hours post-exposure, males and females developed similar physiological changes, including weight loss and increases in enhanced pause (Penh) and pause (PAU), with decreased breathing frequency. Barrier permeability differed in timing, and males entered a resolution phase earlier than females. Both sexes mounted a strong interferon-driven response, as confirmed by single-cell analysis, which revealed interferon alpha and gamma response signatures across all populations. Although the inflammatory response was similar, the sexes diverged in regulation. Injured females showed increased *Hif1a* expression and suppressed *Gpx4* expression in the lung, whereas males showed no significant change. Metabolic profiling of bronchoalveolar lavage fluid completely separated the sexes, with females marked by accumulation of polyunsaturated fatty acids and lysophospholipids, and with arachidonic acid metabolism as the top enriched pathway. Overall, our findings show that males and females share similar physiological markers of lung injury and an inflammatory response but differ in lipid metabolism and antioxidant capacity in SEB-induced ARDS.

## 1 Introduction

### 1.1 Acute Respiratory Distress Syndrome

Acute respiratory distress syndrome (ARDS) is a life-threatening condition with hypoxemic respiratory failure characterized by diffuse alveolar damage, increased vascular permeability, and an impaired inflammatory response. Triggers include bacterial and viral infections, direct lung injury, and indirect insults(1–3). Approximately 100,000 individuals within the US suffer from ARDS each year. Although the development of targeted therapeutics is advancing, the mortality rate ranges from 20-40%. Evidence shows that biological sex significantly influences ARDS susceptibility, immune response, and mortality (3, 4). Evidence has shown that females are more likely to develop ARDS, but males have an increased mortality rate (5–7). However, a large observational study revealed that females who have severe ARDS have an increased risk of hospital mortality compared to males(8, 9). Such evidence reveals sexual dimorphism in pathophysiology, specifically at the severe end of the disease. These clinical observations suggest that the mechanisms driving variation in severe mortality require exploration. Key immunological differences between the sexes have been established and may be influencing ARDS outcomes. Across most age groups, females are less affected by ARDS, a phenomenon attributed to an intrinsic protective response (8).

### 1.2 Sex Differences in the Immune Response

Biological sex influences both immune responses and their proportions (1, 3, 5, 7, 8, 10). The literature shows that females exhibit robust innate and adaptive immune responses, a pattern conserved across species. This heightened immune activity increases susceptibility to autoimmune and inflammatory diseases (7). Conversely, males are more prone to infections. (11). Broadly, estrogen activates the immune system, whereas testosterone has immunosuppressive effects (12). Immune cells express androgen receptors (AR), progesterone receptors (PR), and estrogen receptors (ERα and ERβ), which function as ligand-dependent transcription factors (11). Estrone (E1), 17-beta-estradiol (E2), and estriol (E3) are endogenous estrogens, with E2 as the most abundant in both sexes (13). Genes encoding proteins involved in innate and adaptive signaling are predominantly located on the X chromosome, indicating sex-specific induction (8, 9). X chromosome immunoregulatory genes include *Foxp3*, CD40L, *Iltrg*, and toll-like receptors (TLRs) 3,7,9 (8, 14). Some genes can escape X-inactivation, allowing females to express them biallelically, providing a mechanism for sex bias in immune signaling independent of hormones.

### 1.3 Staphylococcal Enterotoxin B as a Model for ARDS

Staphylococcal enterotoxin B (SEB) is a superantigen produced by *Staphylococcus aureus*. Unlike conventional antigens, it binds directly to MHC II on antigen-presenting cells (APCs), cross-linking MHC II with the Vβ receptor on T cells (6, 15–18). Through this process, SEB can activate up to 20% of the body’s T cells, triggering a cytokine storm characterized by the release of IFN-γ, TNF-α, and IL-2 (19). In murine models, sequential intranasal (IN) and intraperitoneal (IP) injections of the toxin reproduce the hallmark features of ARDS, including neutrophilic alveolar infiltration, disruption of pulmonary vessels, and influx of protein-rich edema into the alveolar space. Human ARDS is characterized by elevated levels of IL-6, IL-8, and soluble TNF receptor-1, which serve as biomarkers for hyper- and hypo-inflammatory ARDS sub-phenotypes (20). Bulk RNA sequencing of human ARDS tracheal aspirates showed that individuals in the hyperinflammatory subset have increased IFNγ-stimulated gene expression and T cell receptor signaling, accompanied by CXCL9 and CXCL10 expression (20). Therefore, SEB-induced ARDS models the T cell- and interferon-dependent arm of ARDS, which is relevant to the sex-dependent interferon responses examined in this study.

## 2 Materials and Methods

### 2.1 Animals

Male and female C3H/HeJ mice (8–10 weeks old) were obtained from Jackson Laboratories and housed under specific pathogen-free (SPF) conditions with ad libitum access to food and water. C3H/HeJ mice carry a Tlr4 mutation, making them hyporesponsive to lipopolysaccharide. This strain of mice was selected for this study to ensure that the inflammatory response to SEB was attributable to its super-antigenic activity rather than to endotoxin contamination. All experiments were conducted in accordance with the Institutional Animal Care and Use Committee (IACUC) guidelines and approved protocols.

### 2.2 Murine Model of Acute Respiratory Distress Syndrome

Eight-week-old C3H/HeJ mice were randomly assigned to two experimental groups: vehicle (VEH) control or SEB (Toxin Technologies, Cat.# BT202) only. Each group consisted of 3–5 mice per sex per experiment. Prior to administration, mice were anesthetized in a Kent Scientific VetFlo chamber with isoflurane (Covetrus, #11695067772) vapor at 2.5% for 10 minutes. To induce ARDS, SEB (5 µg/mouse) was administered intranasally (IN) in 25 µL of phosphate-buffered saline (PBS); control mice received 25 µL of sterile PBS by the same route. Two hours after intranasal exposure, mice received an intraperitoneal (IP) injection of SEB (2 µg/mouse) in 100 µL of PBS; control mice received a 100 µL IP injection of sterile PBS. All experiments were terminated 72 hours after enterotoxin administration, except for time-course and resolution studies, which extended to 192 hours.

### 2.3 Clinical Assessments

Body weight was recorded daily and reported as the percentage change from baseline. Lung function was assessed by unrestrained whole-body plethysmography (WBP) using the Buxco FinePointe System (Data Sciences International), which was calibrated before each use according to the manufacturer’s instructions. Animals were acclimated to the chamber for 10 minutes, and data were collected over 10 minutes. Three parameters were recorded: pause (PAU), enhanced pause (Penh), and breathing frequency (f). PAU is considered a dimensionless index that is derived from the expiratory and relaxation times, while Penh is a measurement calculated from the PAU and the ratio of peak expiratory flow. Penh measures airway reactivity by evaluating the shape of the airflow pattern as the animal breathes (21).

### 2.4 Sample Collection

At the endpoint, mice were euthanized by inhalation of isoflurane. A 27-gauge needle was inserted into the inferior vena cava for blood collection. Before the retrieval of bronchoalveolar lavage fluid (BALF) and lung tissue, with a 20-gauge needle, mice were perfused with sterile 1x PBS via the left ventricle to remove blood from the vasculature. For BALF collection, we inserted an 18-gauge blunt needle into the trachea twice, inflated the lung with 500 uL of sterile 1X PBS (total volume 1 mL), then drew it back out for collection. The samples were stored at -80°C until downstream analysis. BALF protein concentrations were determined by BCA Protein Assay (Thermo Scientific Pierce BCA Protein Kit, Cat. # A55861). Lung tissue was flash-frozen in liquid nitrogen and stored at -80°C for quantitative polymerase chain reaction (q-PCR).

### 2.5 RNA Sequencing and Pathway Analysis

Total RNA was extracted from lung tissues using the RNeasy Mini Kit (Qiagen, Cat #74104) following the manufacturer’s protocol. RNA purity and integrity were assessed using a NanoDrop spectrophotometer (Thermo Scientific, NanoDrop One) and an Agilent 2100 Bioanalyzer, and only samples with RNA integrity numbers (RIN) above 8.0 were selected for sequencing. RNA library preparation and high-throughput sequencing were performed by Novogene Corporation (Sacramento, CA). Libraries were prepared using Novogene’s standard mRNA sequencing protocol, and paired-end 150-bp reads were generated on the Illumina NovaSeq 6000 platform. Raw reads underwent quality control with fastp, and clean reads were aligned to the mouse reference genome (GRCm38) using STAR. Gene-level counts were obtained using featureCounts, and differential gene expression was analyzed using DESeq2. Genes with an adjusted p-value (false discovery rate, FDR) < 0.05 were considered differentially expressed.

### 2.6 Single-Cell Sequencing Analysis

Following lung perfusion, the heart, trachea, thymus, and surrounding connective tissue were removed. Lung lobes from each mouse were placed in a gentleMACS C Tube containing 2.4 mL of 1× Buffer S, 100 µL of Enzyme D, and 15 µL of Enzyme A, and single-cell suspensions were produced using the Mouse Lung Dissociation Kit (Miltenyi Biotec, Auburn, CA, USA; #130-095-927) according to the manufacturer’s protocol. Tissue was dissociated on a gentleMACS Dissociator using program m_lung_01, incubated for 30 minutes at 37 °C with gentle rotation, and processed using program m_lung_02. Suspensions were passed through a 70 µm strainer, washed with 1× PBS, and centrifuged at 1,300 rpm for 10 minutes. Red blood cell (RBC) lysis was conducted using Thermo Scientific Chemicals Cell Lysis Buffer (AAJ62150AP). Cell number and viability were determined using the Eve Plus Automated Cell Counter. Lung tissue from three mice of each sex in each treatment group was pooled, yielding one library per group and four libraries in total. Single-cell RNA sequencing (scRNA-seq) was performed using the Chromium Next GEM Single Cell 5′ Kit v2 (10x Genomics, Pleasanton, CA, USA). Cells were washed in 10x Genomics buffer, and approximately 3,000 cells per treatment group were loaded onto a Chromium Next GEM Chip K to generate single-cell Gel Bead-In Emulsions (GEMs); gene expression libraries were prepared according to the manufacturer’s protocol. Libraries were sequenced on an Illumina NextSeq 550 platform (San Diego, CA, USA) at a minimum depth of 30,000 mean reads per cell. Raw sequencing data were processed using the Cell Ranger pipeline, and reads were aligned to the mouse mm10 reference genome. Downstream analysis was performed in R using Seurat (v5.3.0). Cells with fewer than 500 UMIs or greater than 25% mitochondrial reads were excluded. After filtering, 12,982 cells were retained for analysis (female SEB, 4,542; female vehicle, 1,703; male SEB, 3,725; male vehicle, 3,012). Counts were log-normalized with a scale factor of 10,000, and 2,000 variable features were selected using the variance-stabilizing transformation. We scaled and reduced the data by principal component analysis and used the first 30 principal components for nearest-neighbor graph construction and UMAP embedding. Louvain clustering was applied at a resolution of 0.5 to define 21 transcriptionally distinct cell populations, which were annotated using published murine lung single-cell atlases (22, 23). Cluster names containing a gene symbol denote the transcript that most strongly distinguishes that cluster in our data and are not intended to designate previously defined subsets. Sex and library of origin are fully confounded in this design, batch integration could not be applied without also removing the biological effect of interest; libraries were therefore merged without integration. Cluster assignment may accordingly reflect library of origin in addition to biological identity, and population proportions were not interpreted.

Male and female libraries were prepared and sequenced separately at different depths. Before processing, median depth ranged from 1,820 UMIs per cell in SEB-treated females to 9,056 UMIs per cell in SEB-treated males, a fivefold difference accompanied by an approximately threefold difference in genes detected per cell. Counts were therefore equalized by binomial thinning prior to differential expression analysis. Following thinning, median depth ranged from 1,764 to 1,816 UMIs across the four libraries, a residual difference of 3% (Supplementary Table S1). Equalization was applied within and between sexes: the male SEB and vehicle libraries differed 1.95-fold in median depth before thinning and 1.00-fold afterward. We performed dimensionality reduction, clustering, and annotation on the full dataset to avoid distortion from downsampling and used the thinned dataset for differential expression analysis (Supplementary Table S2). We assessed differential expression within each sex between SEB-treated mice and sex-matched vehicle controls, ensuring each comparison was internally controlled for library of origin. Clusters annotated with a marker gene were tested for enrichment of that gene relative to sibling clusters. We merged two clusters initially annotated as alveolar macrophages because the marker distinguishing them was detected at equivalent rates in both (Supplementary Table S3). Analysis was restricted to populations containing at least 30 cells in both the SEB and vehicle libraries of a given sex; cell numbers per population are provided in the supplementary tables. We performed differential expression analysis using the Wilcoxon rank-sum test without a log-fold-change threshold at the testing stage, so we evaluated all expressed genes for ranking. Genes with an adjusted p-value < 0.05 and |log_2_ fold change| > 0.5 were considered differentially expressed. We excluded mitochondrial, ribosomal, hemoglobin, and uncharacterized genes (*mt-*, *Rps*, *Rpl*, *Mrps*, *Mrpl*, *Hba-*, *Hbb-*, *Gm*, and *Rik*) before ranking. Gene set enrichment analysis was performed using the fast gene set enrichment analysis (fgsea) package against the mouse Hallmark collection, with genes ranked by sign(log_2_ fold change) × −log_10_(p). Gene sets with a false discovery rate < 0.05 were considered enriched. Direct comparisons between sexes were not performed on the single-cell data, as each group was represented by a single library and such comparisons would confound sex with library of origin.

### 2.7 Metabolomics

BALF samples (n=3/group/sex) were shipped on dry ice to General Metabolomics (Durham, NC) for untargeted LC-MS quantification in both positive and negative ionization. The company’s proprietary pipeline processed the unprocessed spectral data for peak alignment, metabolite identification, and feature extraction. The normalized intensity values were imported into MetaboAnalyst 6.0 for statistical analysis, fold-change calculations, and pathway enrichment analysis. Of the 736 detected features, 184 (25%) were removed by the interquartile range (IQR) data filter, leaving 552 features for analysis. The data were normalized by the median, log_10-_transformed, and Pareto-scaled. The group comparisons used moderated t-tests with the empirical Bayes method (limma), which is best for smaller sample sizes, with Benjamini-Hochberg correction for multiple comparisons. Pathway analysis was conducted using globaltest with relative-betweenness centrality topology weighting against the KEGG *Mus musculus* library. Additionally, this analysis was performed using a reference metabolome of platform-detectable features rather than the full library pathway. This is to ensure that the observed enrichment reflects biological differences rather than metabolite coverage. Metabolite annotations are based on accurate mass and spectral library matching without confirmation of authentic standards; some features have multiple library matches, and full annotations are provided in the Supplement.

### 2.8 Quantitative Polymerase Chain Reaction

Total RNA was extracted from lung tissue using TRIzol Reagent (Invitrogen, Carlsbad, CA, USA; #15-596-026) according to the manufacturer’s instructions. Tissue was homogenized in 1 mL of TRIzol using a VWR Series 200 homogenizer. RNA was precipitated with 200 µL chloroform, 500 µL isopropanol, and 1 mL 75% ethanol as described in the manufacturer’s protocol, then resuspended in nuclease-free water. RNA concentration and purity were assessed using the NanoDrop One spectrophotometer. Complementary DNA was synthesized from 180 ng of total RNA using the ZymoScript RT PreMix Kit (Zymo Research, Irvine, CA, USA; #R3012) under the following conditions: 2 min at 25°C, 10 min at 42°C, followed by 1min at 95 °C. Quantitative PCR was performed in 20 µL reactions containing SsoAdvanced Universal SYBR Green Supermix (Bio-Rad, Hercules, CA, USA; #1725271) at 1× final concentration, 0.7 µM of each primer, and 20 ng of cDNA, on a CFX96 Touch Real-Time PCR Detection System (Bio-Rad). Cycling conditions were 95 °C for 30 seconds, followed by 40 cycles of 95 °C for 15 seconds and 59 °C for 30 seconds. Melt curve analysis was performed from 65 °C to 95 °C in 0.5 °C increments to confirm amplification of a single product. Each sample was assayed in duplicate, and no-template controls were included on every plate. Custom DNA oligonucleotides were purchased from Integrated DNA Technologies (Coralville, IA, USA) and resuspended to a 100 µM stock in nuclease-free water; working solutions were prepared by 1:10 dilution. Primer sequences for all targets are provided in Table 1. Gene expression was normalized to the housekeeping gene ribosomal protein L13a (*Rpl13a*), and relative fold change was calculated using the comparative ΔΔCt method with each sex-matched vehicle group set to 1.

**Table 1.**
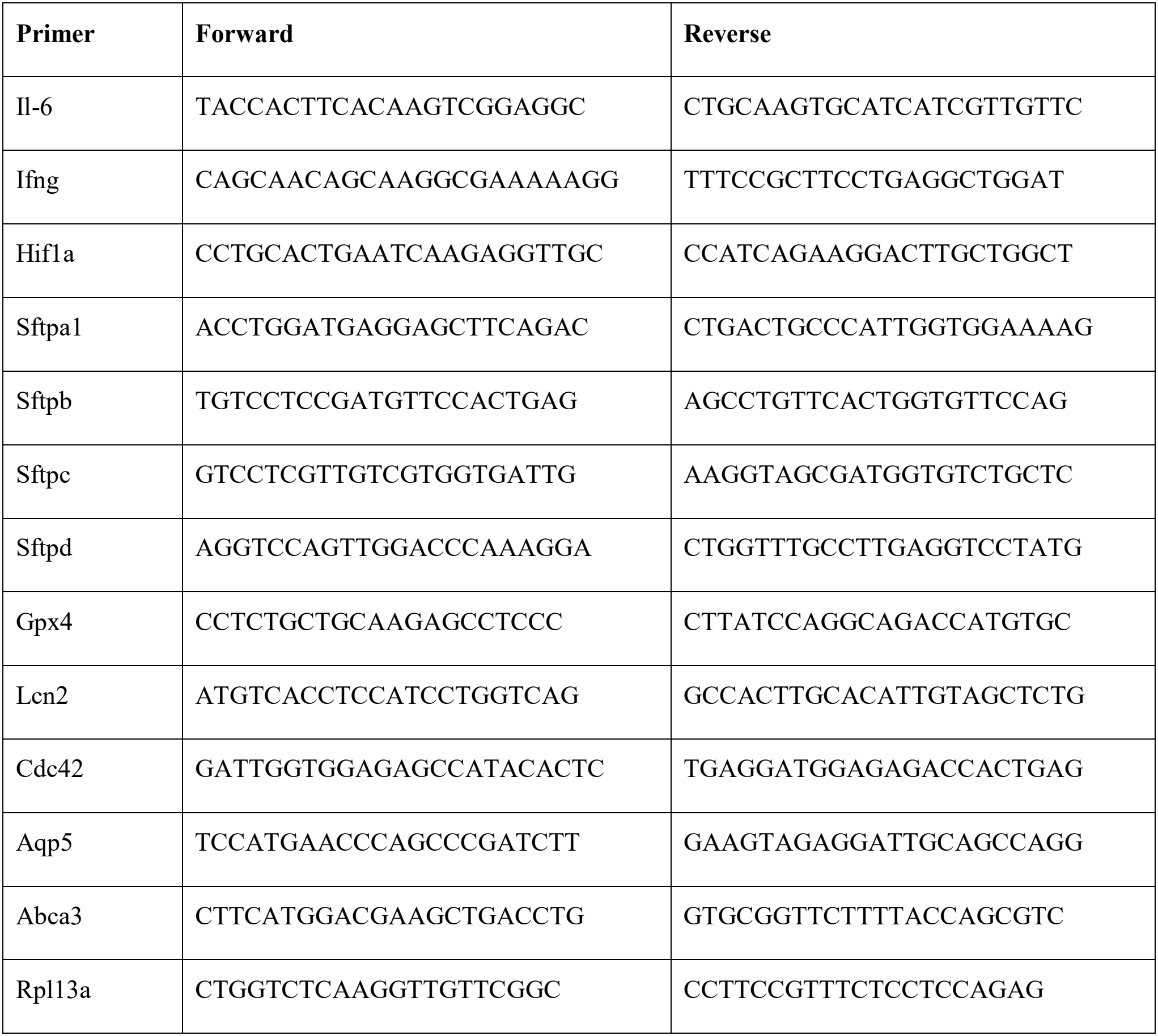
Primer sequence used for quantitative-real time PCR.

### 2.9 Enzyme-linked Immune-sorbent Assay (ELISA)

The BALF samples were analyzed for concentrations of pro- and anti-inflammatory cytokines using ELISA MAX Deluxe Standard sets IL-6 and IFN-γ (BioLegend, Cat#431304 & 430815) according to the manufacturer’s handbook.

### 2.10 Flow Cytometry of Lung Myeloid Populations

Separate cohorts of mice were used for flow cytometry: female and male mice received vehicle (n = 3 females, 4 males) or SEB (n = 4 per sex) as described in Section 2.2. We harvested lungs at 72 hours after exposure; additionally, we processed and acquired male and female cohorts in separate experimental runs. We perfused the lungs with 1X PBS through the right ventricle, then excised and dissociated samples as described in Section 2.6. We washed the cell suspension, resuspended it in FACS buffer, and determined total viable cells per lung by cell count with trypan blue exclusion before staining. One million cells were incubated with Fc block (TruStain FcX anti-mouse CD16/32, BioLegend Cat#101319) for 30 minutes at 4 °C. Antibodies, fluorophores, and dilutions are listed in Table 2. Compensation was performed with single-stained cell suspensions. A minimum of 250,000 events were acquired per sample on the BD FACSymphony A5 SE cytometer, and data were analyzed in FlowJo v 10.10.0. Alveolar macrophages (SiglecF+CD11c+) and SiglecF− macrophages (CD68+CD11b+) were gated on opposite sides of the SiglecF split within the Ly6G-negative gate. We first excluded debris by FSC-A and SSC-A, then excluded doublets by FSC-H versus FSC-A. From single cells, we gated CD45+ leukocytes; and from that gate we identified neutrophils as Ly6G+Ly6C+. The Ly6G− fraction was split by SiglecF expression: alveolar macrophages were SiglecF+CD11c+ and the SiglecF− gate was further resolved for macrophages as CD68+CD11b+. Within that macrophage gate, cells were further divided by CD80 and CD206 expression into CD80+CD206+, CD80+CD206−, CD80−CD206+ and CD80−CD206− populations, which are reported as a percentage of the CD68+CD11b+ parent gate. Population frequencies are otherwise reported as a percentage of CD45+ leukocytes. We calculated absolute cell numbers per lung by multiplying the total viable cell count for that lung by the product of the percent-of-parent frequencies along the gating path from the first gate to the population of interest, which is equivalent to multiplying the total viable cell count by the fraction of acquired events falling within that gate. Per-animal gating statistics, population frequencies, and derived absolute cell numbers are provided in Supplementary Table S9.

**Table 2.** Flow cytometry antibody panel.

| **Marker** | **Fluorophore** | **Supplier** | **Catalogue** | **Dilution** |
|---|---|---|---|---|
| CD45 | PerCP | BioLegend | 103129 | 1:100 |
| CD11b | Alexa Fluor 700 | BioLegend | 101222 | 1:200 |
| Ly6G | APC/Fire 810 | BioLegend | 127669 | 1:400 |
| Ly6C | Brilliant Violet 570 | BioLegend | 128029 | 1:400 |
| CD11c | Brilliant Violet 650 | BioLegend | 117339 | 1:200 |
| CD170 (Siglec-F) | Kiravia Blue 520 | BioLegend | 155521 | 1:400 |
| CD68 | Brilliant Violet 421 | BioLegend | 137017 | 1:200 |
| CD80 | PE-Cy7 | BioLegend | 104733 | 1:200 |
| CD206 | Brilliant Violet 711 | BioLegend | 141727 | 1:100 |

### 2.11 Statistical Analysis

Statistical analysis was performed in GraphPad Prism 10. Comparisons between groups were made using an unpaired t-test. To compare treatment and sex for interaction, a two-way ANOVA with Tukey’s correction for multiple comparisons was performed. The data are presented as +/- SEM, and *p* <0.05 was considered statistically significant. For the flow cytometry data, because male and female cohorts were acquired in separate runs, comparisons were made between vehicle- and SEB-treated animals within each sex using unpaired two-tailed Welch t-tests, which do not assume equal variance. Where a sex-by-treatment interaction is reported, it was obtained by two-way ANOVA with Type III sums of squares to accommodate the unbalanced design, computed on both untransformed and log-transformed values, and both results are reported.

## 3 Results

### 3.1 Characterization of ARDS

To examine the impact of biological sex on ARDS pathogenesis, we used the well-established SEB-induced ARDS model (6, 17), in which the mice receive an IN SEB injection followed by an IP injection two hours later (Fig. 1A). Injured mice of both sexes lost a significant percent of body weight compared to their sex matched vehicle controls at 72 hours (males p=.0090, females p=.0032), with no significant difference between the SEB-treated sexes at 72 hours (p=.4450; Fig. 1B). Respiratory function was assessed by unrestrained whole-body plethysmography and reported as enhanced pause (Penh), pause (PAU), and breathing frequency (f). Relative to sex-matched vehicle controls, SEB increased Penh and PAU and decreased f in both sexes (Fig. 1C–E). BALF protein concentration, a measure of alveolar–capillary permeability, was significantly increased in SEB-treated females relative to their vehicle controls at 72 hours, whereas the increase in SEB-treated males did not reach significance (Fig. 1F). Except for alveolar–capillary permeability, SEB-treated males and females therefore developed comparable physiological manifestations of disease at 72 hours.

**Figure 1.**
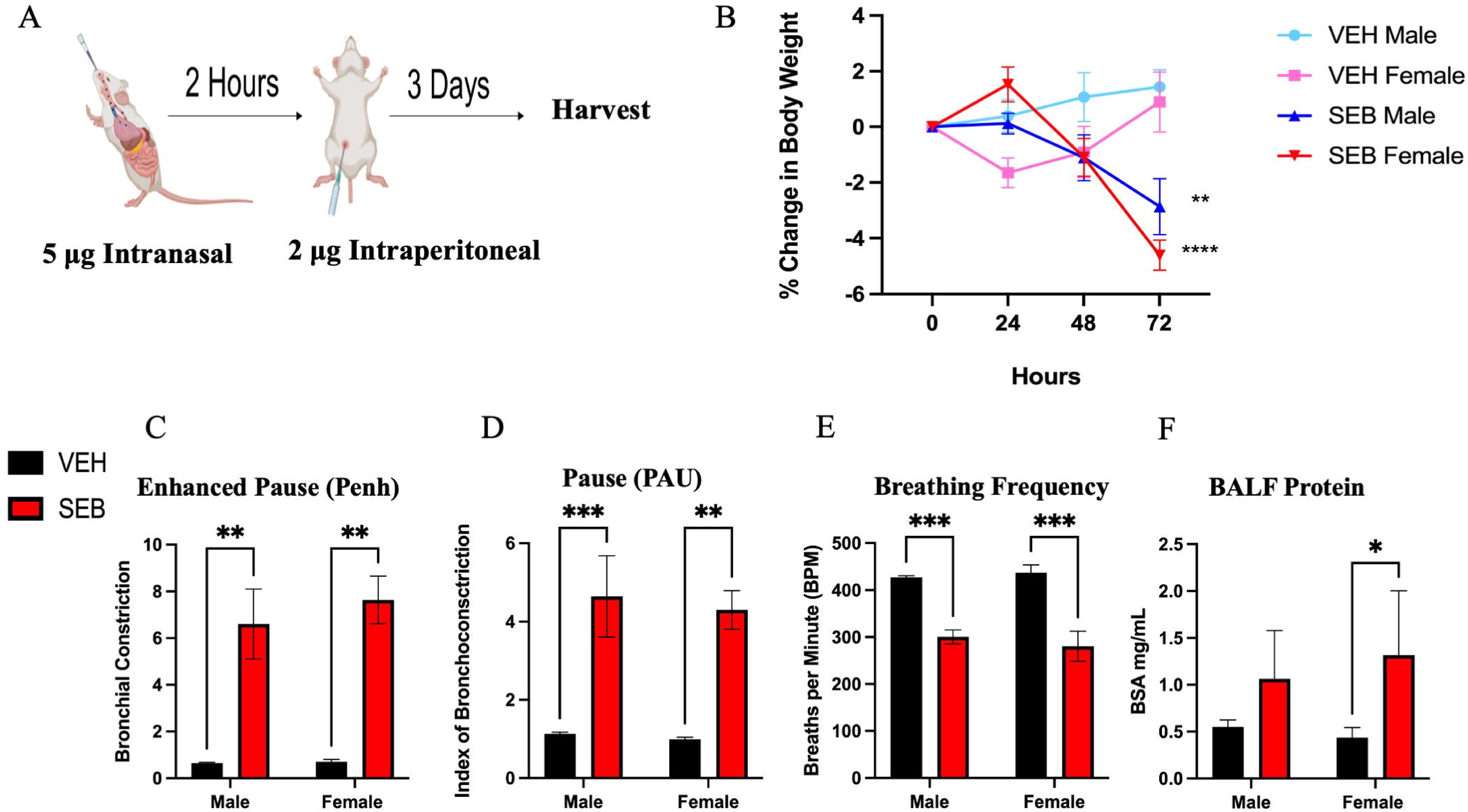
SEB induces comparable physiological injury in male and female mice. **(A)** Experimental design. Mice received 5 µg SEB intranasally, followed 2 hours later by 2 µg intraperitoneally, with tissue collected at 72 hours. **(B)** Percent change in body weight from baseline over 72 hours in vehicle- and SEB-treated males and females. **(C)** Enhanced pause (Penh) and **(D)** pause (PAU), dimensionless indices derived from the airflow waveform and reported as relative indices of airway obstruction rather than as direct measures of airway resistance, and **(E)** breathing frequency (f), in breaths per minute, each measured at 72 hours by unrestrained whole-body plethysmography (Buxco FinePointe, Data Sciences International). **(F)** Total BALF protein concentration at 72 hours. In **(C–F),** black bars denote vehicle and red bars denote SEB. n = 5 mice per sex per group. Data are mean ± SEM. Panels **(C–F)** were analyzed by two-way ANOVA with Tukey’s multiple-comparison test; panel **(B)** was analyzed by repeated-measures two-way ANOVA. In **(B),** asterisks denote comparison with the sex-matched vehicle control at 72 hours. *p < 0.05, **p < 0.01, ***p < 0.001, ****p < 0.0001.

### 3.2 Resolution Differences in the Sexes

Given the divergence in alveolar barrier permeability at 72 hours between the sexes, we investigated whether this difference reflected a difference in recovery rate. We assessed a separate cohort of SEB-treated mice by plethysmography at 96-, 144-, and 192-hours post-exposure (n = 4 per sex per timepoint). In this study, we compared each sex against its own 96-hour value and compared sexes at matched time points. All three respiratory function parameters improved over this interval in both sexes, but at different rates. Penh decreased between 144 and 192 hours significantly (Fig. 2A). Penh was significantly higher in females than in males at 144 hours, when the male response had already stabilized. Pause followed a similar pattern: males declined significantly from 96 to 144 hours and remained unchanged thereafter, while females continued to decline through 192 hours (Fig. 2C). Breathing frequency, which was depressed at 96 hours, recovered significantly by 144 hours in males but not until 192 hours in females (Fig. 2B). Across all three measures, the sexes converge by 192 hours, with males stabilizing approximately 48 hours earlier than females. Since these cohorts did not include vehicle-treated animals, we cannot determine whether either sex returned fully to baseline; instead, the data indicate that males stabilized earlier.

**Figure 2.**
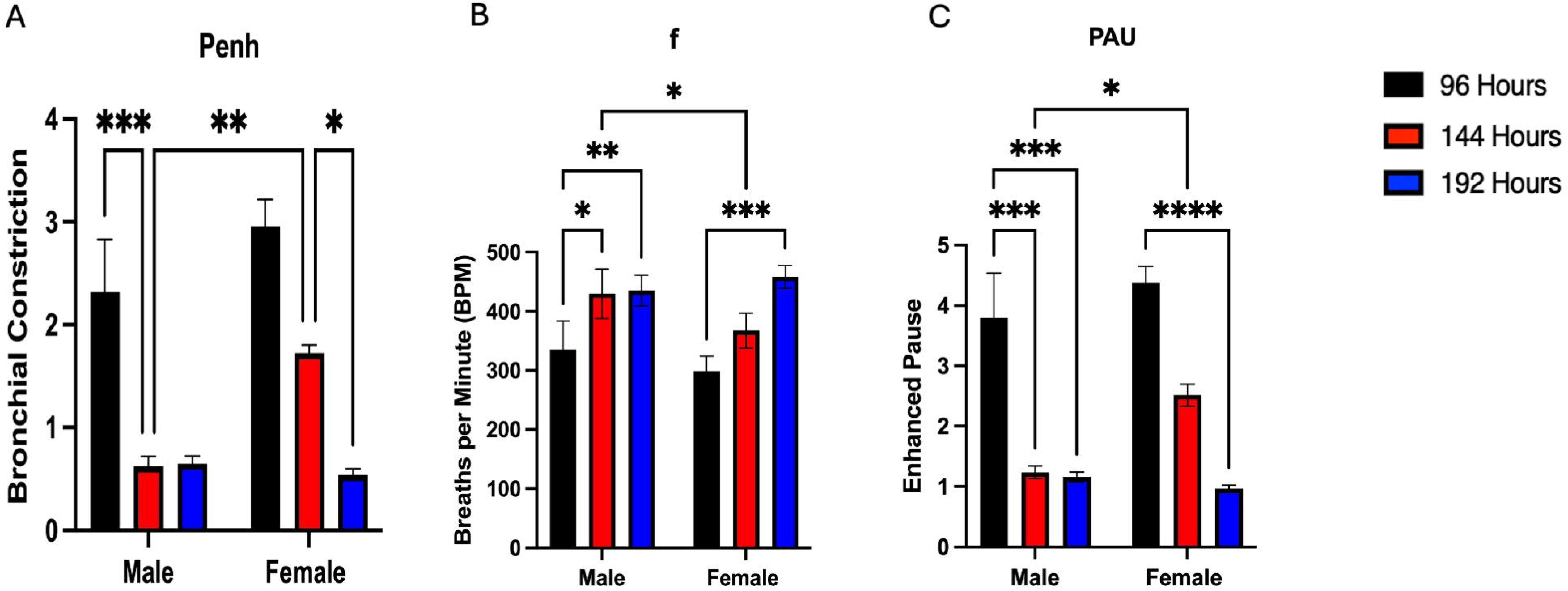
Males reach resolution earlier than females. Separate cohorts of SEB-treated mice were assessed by whole-body plethysmography at 96, 144, and 192 hours post-exposure (n = 4 mice per sex per timepoint); no animal was assessed at more than one timepoint. **(A)** Enhanced pause (Penh), **(B)** breathing frequency (f), expressed as breaths per minute, and **(C)** pause (PAU). Black bars, 96 hours; red bars, 144 hours; blue bars, 192 hours. Data are presented as mean ± SEM. Statistical significance was determined by ordinary two-way ANOVA (sex × time) with Šídák’s correction for multiple comparisons. Brackets within a sex denote comparisons between time points; brackets spanning the two groups denote comparisons between sexes at the indicated time point. *p < 0.05, **p < 0.01, ***p < 0.001, ****p < 0.0001. Penh and PAU are dimensionless indices derived from the shape of the expiratory airflow waveform and are not direct measurements of airway resistance. Vehicle-treated animals were not included in these cohorts; comparisons are made within each sex against its own 96-hour value rather than against an untreated control, and the data therefore establish the relative timing of stabilization between the sexes rather than a return to baseline.

### 3.3 Sexual Dimorphism in the Transcription Responses in SEB-Induced ARDS

To characterize transcriptional changes across whole lung tissue during SEB-induced ARDS, we performed bulk RNA sequencing and compared SEB-treated mice with sex-matched vehicle controls. Both sexes mounted a strong response, with thousands of differentially expressed genes in each comparison (Fig. 3B). Many of the most significantly induced transcripts were shared between the sexes, including *C3ar1*, *Hal*, *Gatm*, *Mafb*, and *Krt18*, while *Colq*, *Tet1*, *Slc24a4*, and *Prkce* were reduced in both. In SEB-treated females, induced transcripts included the macrophage scavenger receptor *Msr1*, *Tgfbi*, the iron-sequestering protein *Lcn2*, and the T cell genes *Cd8a* and *Pdcd1*. In males, interferon-associated signaling was prominent, with the induced transcripts including the guanylate-binding proteins *Gbp8* and *Gbp10*, the Th1-recruiting chemokines *Cxcl9* and *Cxcl10*, and the antigen presentation-associated genes *H2-T23* and *Tap1*, along with the glucocorticoid-responsive genes *Tsc22d3* and *Fkbp5* and the immunometabolic regulator *Acod1*. Direct comparison of SEB-treated males and females identified *Siglech*, *Alox15*, *Akr1c14*, *Gata2*, *Tcf23*, and *Fam107a* among the most differentially expressed autosomal genes (Fig. 3A). Vehicle-treated animals of both sexes are shown alongside the SEB groups so that differences present at baseline can be distinguished from those induced by SEB. Sex-linked transcripts (*Xist*, *Kdm5c*, *Kdm6a*, *Uty*, *Ddx3y*, *Eif2s3y*) were among the most significant genes in this comparison and served as an internal identity control; they are excluded from Fig. 3A so that autosomal differences remain visible on the color scale and are shown in Supplementary Figure S1. *Alox15*, a lipoxygenase that oxygenates polyunsaturated fatty acids into lipid mediators, was female-biased in this comparison. This difference reflects a significant reduction in SEB-treated males relative to their sex-matched vehicle controls (log_2_FC = −1.52, p_adj_ = 0.019) rather than induction in females. *Tsc22d3*, which encodes the glucocorticoid-induced leucine zipper (GILZ), was significantly upregulated in males (log_2_FC = +1.19, p_adj_ = 1.0 × 10^−5^) but not in females, and the sex-by-treatment interaction confirmed a significant difference between the sexes (p_adj_ = 0.006). GILZ is an anti-inflammatory mediator that suppresses NF-κB signaling, suggesting greater glucocorticoid signaling in males during SEB-induced ARDS (22–24).

**Figure 3.**
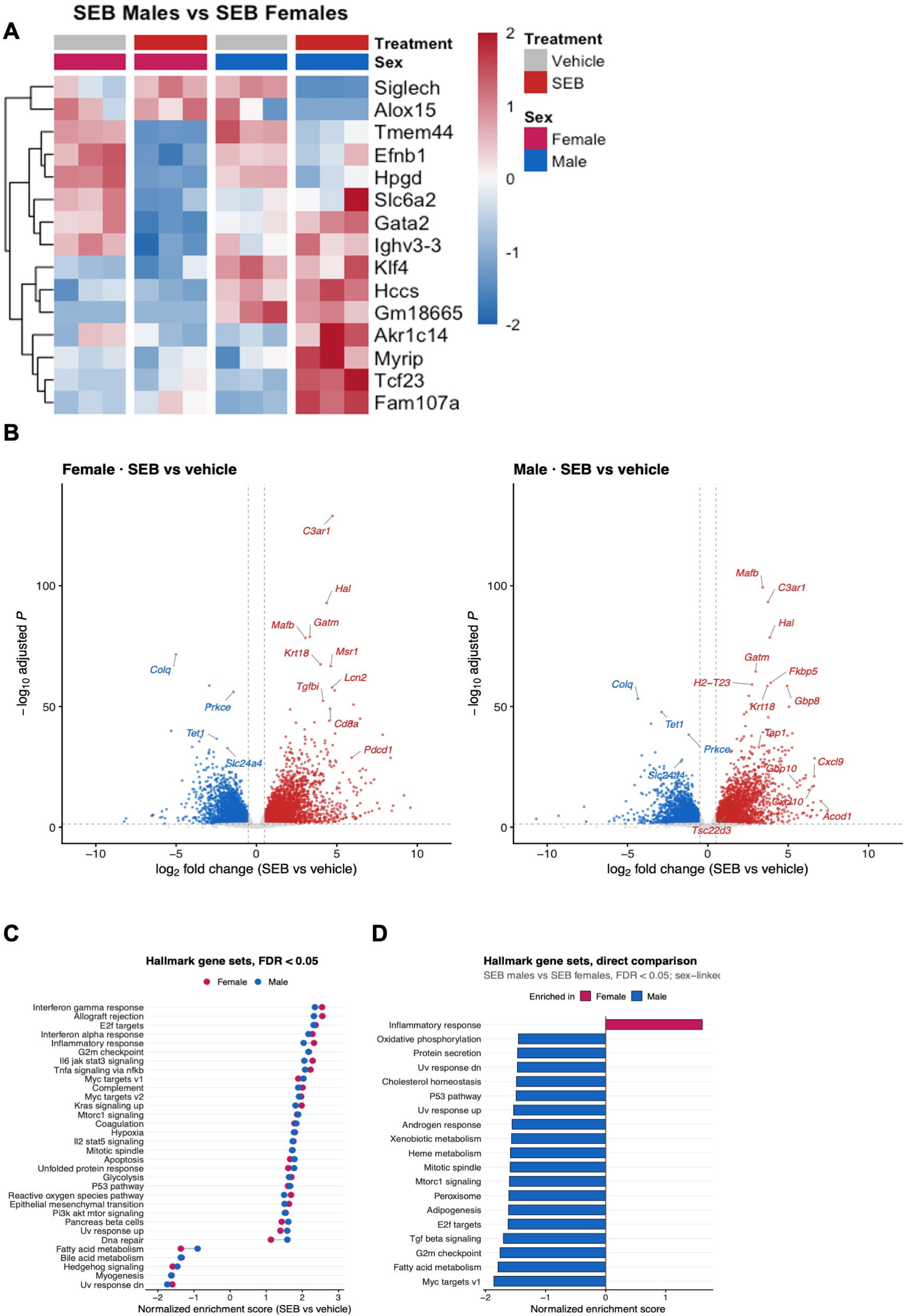
Bulk transcriptional response to SEB in male and female lungs. Whole-lung RNA sequencing was performed on SEB- and vehicle-treated male and female mice (n = 3 per group). **(A)** Heatmap of the most differentially expressed autosomal genes between SEB-treated males and females. Values are row-scaled (z-score), and rows are ordered by hierarchical clustering. Annotation bars indicate treatment (gray, vehicle; red, SEB) and sex (pink, female; blue, male). Vehicle-treated animals are shown alongside the SEB groups to distinguish baseline differences from those induced by SEB. Sex-linked transcripts were excluded so that autosomal differences remain visible on the color scale and are shown in Supplementary Figure S1. **(B)** Volcano plots of differential expression in SEB-treated animals relative to sex-matched vehicle controls, female (left) and male (right). Dashed lines indicate the significance and fold-change thresholds; colored points exceed both, with red indicating increased and blue decreased expression after SEB. Selected transcripts are labeled. **(C)** Hallmark gene sets enriched in SEB-treated animals relative to sex-matched vehicle controls (FDR < 0.05), showing the normalized enrichment score for each sex. These analyses were computed independently within each sex and therefore do not test differential enrichment between males and females. **(D)** Hallmark gene sets differentially enriched in the direct comparison of SEB-treated males and SEB-treated females (FDR < 0.05), with sex-linked transcripts excluded from the ranked list. Positive scores indicate enrichment in females and negative scores indicate enrichment in males. Ribosomal protein, mitochondrially encoded, and hemoglobin genes were excluded from both the ranked gene lists and the Hallmark gene sets, as described in Section 2.6.

Gene set enrichment analysis against the Hallmark collection identified 32 gene sets enriched in SEB-treated animals relative to sex-matched vehicle controls (FDR < 0.05; Fig. 3C). Interferon gamma and interferon alpha responses were the most strongly enriched in both sexes, followed by allograft rejection, inflammatory response, IL6–JAK–STAT3 signaling, TNFα signaling via NF-κB, and complement. Proliferative gene sets including E2F targets, G2M checkpoint, and Myc targets were also enriched, while fatty acid metabolism, bile acid metabolism, and myogenesis were depleted. Every enriched gene set was shared between the sexes. Since these analyses were computed independently within each sex relative to its own vehicle control, they do not test for differential enrichment between males and females. We therefore performed gene set enrichment analysis on the direct comparison of SEB-treated males and females, excluding sex-linked transcripts from the ranked list (Fig. 3D). Nineteen Hallmark gene sets were differentially enriched between the sexes at FDR < 0.05. Eighteen were enriched in males and comprised two coherent groups: proliferative gene sets including Myc targets, E2F targets, G2M checkpoint, and mitotic spindle; and metabolic programs, including fatty acid metabolism, oxidative phosphorylation, adipogenesis, peroxisome, heme metabolism, xenobiotic metabolism, and cholesterol homeostasis. Inflammatory response was the only gene set enriched in females, while androgen response was among the gene sets enriched in males, providing internal validation of the comparisons. These findings indicate that the sexes differ both in which transcripts are regulated and the transcriptional modules that are activated, with proliferative and metabolic pathways predominating in males and an inflammatory effector signature in females. The interferon responses that dominate the within-sex analyses were not differentially enriched between the sexes, indicating that interferon activation is a shared feature of the response to SEB rather than a site of sexual dimorphism.

### 3.4 Cell Landscape in SEB-Induced ARDS

To identify the pulmonary cell populations contributing to the transcriptional response observed in bulk RNA sequencing, single-cell RNA sequencing was performed on lung tissue from vehicle- and SEB-treated male and female mice (Fig. 4). Unsupervised clustering of 12,982 cells revealed 21 transcriptionally distinct populations, representing myeloid, lymphoid, epithelial, endothelial, and fibroblast lineages (Fig. 4A). Cluster identities were assigned using canonical markers curated from published murine lung single-cell atlases (22, 23). Fig. 4B shows marker expression across all populations. The composition of mononuclear phagocyte populations changed substantially after SEB exposure in both sexes. Resident populations were depleted: alveolar macrophages decreased from 15.5% to 4.5% of recovered cells in females and from 34.4% to 3.7% in males, while interstitial macrophages (*Cx3cr1*+) decreased from 7.5% to 1.1% and 7.6% to 0.6%, respectively. In contrast, monocyte-derived macrophages increased from less than 1% of recovered cells in both vehicle libraries to 29.9% in SEB-treated females and 27.8% in SEB-treated males. The depletion of resident alveolar macrophages, replaced by a monocyte-derived population, is a hallmark of acute lung injury. These proportions are descriptive, as detailed in the methods, and are presented for all four libraries in Supplementary Figure S2. We included five populations with at least 30 cells for differential expression analysis in both libraries of a given sex: alveolar macrophages, neutrophils, B cells, memory T cells, and NK cells. Monocyte-derived and interstitial macrophages did not meet this threshold in either vehicle library, consistent with the compositional changes described above. Cell numbers per population and library are provided in Supplementary Table S2. The magnitude of the transcriptional response varied by population (Fig. 5). Alveolar macrophages showed the largest response in both sexes, with 277 and 288 differentially expressed genes in females and males, respectively; complete differential expression results for every population are provided in Supplementary Table S4. Because cell numbers differ between sexes in three of the five populations, gene counts are directly comparable only where cell numbers are similar. In B cells, with 598 and 529 cells in females and males, respectively, the number of differentially expressed genes was comparable at 45 and 40. In both sexes, NK cells were the only population in which decreased transcripts outnumbered induced transcripts, with 14 of 19 in females and 36 of 50 in males. Across all populations and both sexes, a shared interferon-stimulated program dominated the response (Fig. 5). The interferon-induced transcript *AW112010* was among the most significantly induced genes in alveolar macrophages, B cells, and memory T cells. MHC class I transcripts (*H2-K1*, *H2-Q4*, *H2-T23*) and *B2m* were induced in alveolar macrophages and neutrophils, while *Stat1*, *Ifitm3*, *Gbp2*, and *Zbp1* were induced in neutrophils. The interferon signature was most prominent in alveolar macrophages, where 46 and 62 interferon gamma leading-edge genes reached individual significance in females and males, respectively. These included the guanylate-binding proteins *Gbp2*, *Gbp3*, *Gbp4*, *Gbp5*, and *Gbp8;* the transcription factors *Irf1*, *Irf7*, *Irf9*, *Stat1*, and *Stat2;* the immunoproteasome subunits *Psmb8*, *Psmb9*, and *Psmb10;* and the antigen presentation genes *Tap1*, *B2m*, *Cd74*, and *H2-Aa*. Transcripts reduced after SEB exposure included the lipid transporter *Abcg1* in alveolar macrophages of both sexes, and the immediate-early genes *Fos*, *Atf3*, *Dusp1*, and *Nfkbia* in male neutrophils. In memory T cells, females showed the strongest induction of the granzymes *Gzmb* and *Gzma*, whereas males induced *Plac8*, *Lag3*, *Ctla2a*, and *Ly6c1*. In B cells, both sexes induced *Ly6a*; females additionally induced *Gzmb* and *Cd24a*, while males induced the serine protease inhibitors *Serpina3f* and *Serpina3g* and the monocyte marker *Ly6c2*. In alveolar macrophages, females induced *Fth1* and *Cd44*, whereas males induced the chitinase-like protein *Chil3* and *Serpina3g*. Hallmark gene set enrichment revealed that interferon gamma and alpha responses are enriched in all populations in both sexes (Fig. 5, right panels; Supplementary Table S5). A strong interferon response indicates that this signature is not attributable to a single cell population but reflects a coordinated response across myeloid and lymphoid populations. *Abcg1* was also among the most significantly reduced genes in alveolar macrophages in both sexes, along with *Pparg*, *Cd9*, *Fabp1*, and *Lpl*. *Pparg* is the principal transcriptional regulator of lipid handling in alveolar macrophages, and these genes are among its targets. Since alveolar macrophages are the primary site of pulmonary surfactant lipid catabolism, loss of this gene provides a candidate mechanism for the lysophospholipid accumulation detected in BALF (Fig. 7). Since these proportions derive from a single pooled library per group, the myeloid populations were quantified independently by flow cytometry in separate cohorts of mice (Fig. 8).

**Figure 4.**
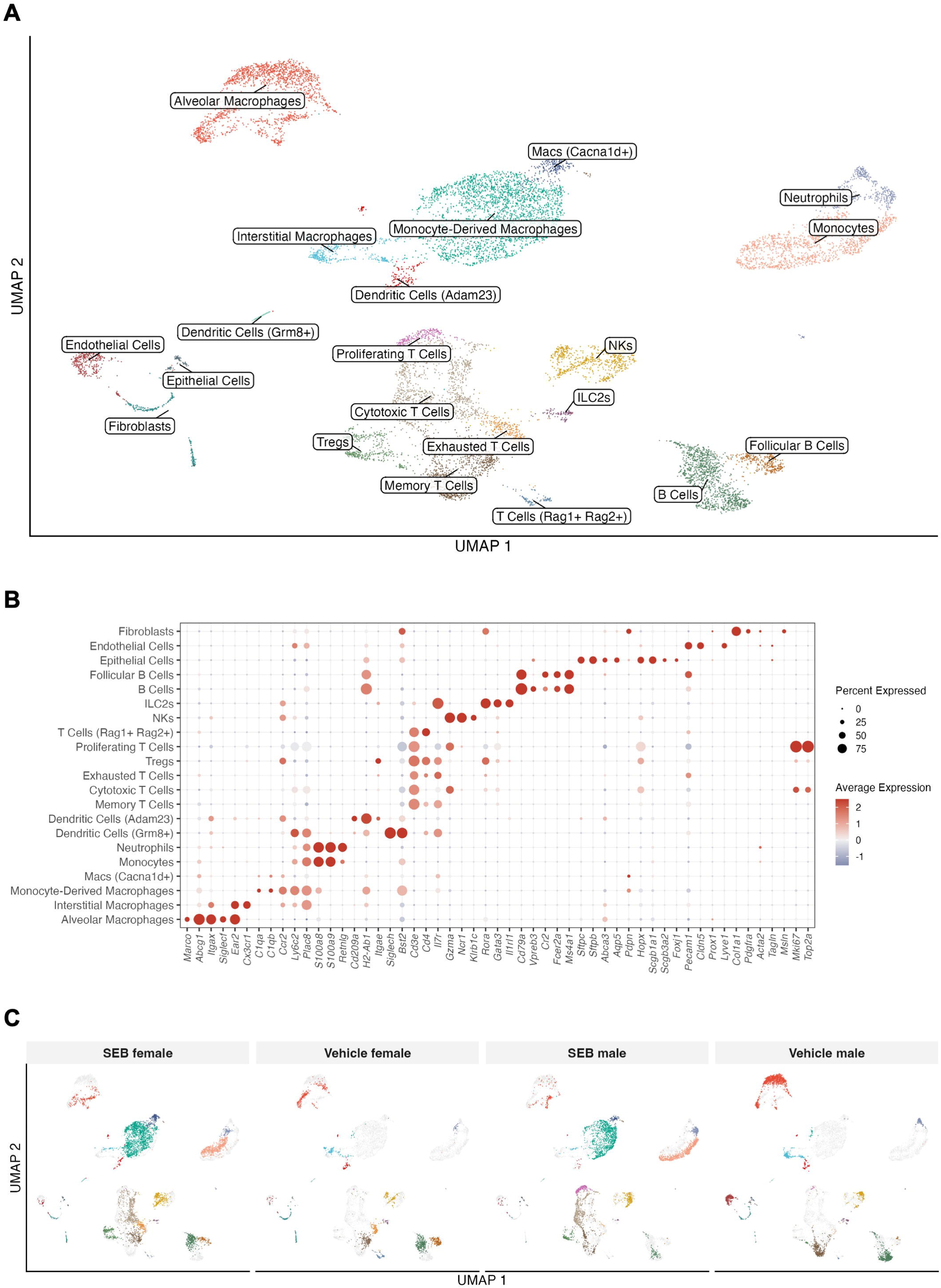
Single-cell landscape of the lung in SEB-induced ARDS. Single-cell RNA sequencing was performed on lung tissue from SEB- and vehicle-treated male and female mice (n = 3 animals pooled per library, one library per group). **(A)** Uniform manifold approximation and projection (UMAP) of 12,982 cells, colored by population. Unsupervised clustering identified 21 transcriptionally distinct populations representing myeloid, lymphoid, epithelial, endothelial, and fibroblast lineages. Cluster identities were assigned using canonical markers curated from published murine lung single-cell atlases (22, 23). Each cluster annotated with a marker gene was tested for enrichment of that gene relative to sibling clusters (Supplementary Table S3). **(B)** Expression of canonical lineage markers across all populations. Dot size indicates the percentage of cells within a population expressing the gene; color indicates scaled average expression. **(C)** UMAP from panel A, separated by library, with all cells shown in gray behind those recovered from each library. Counts were downsampled by binomial thinning prior to analysis to equalize sequencing depth across libraries. Cell numbers per population and library are provided in Supplementary Table S2.

**Figure 5.**
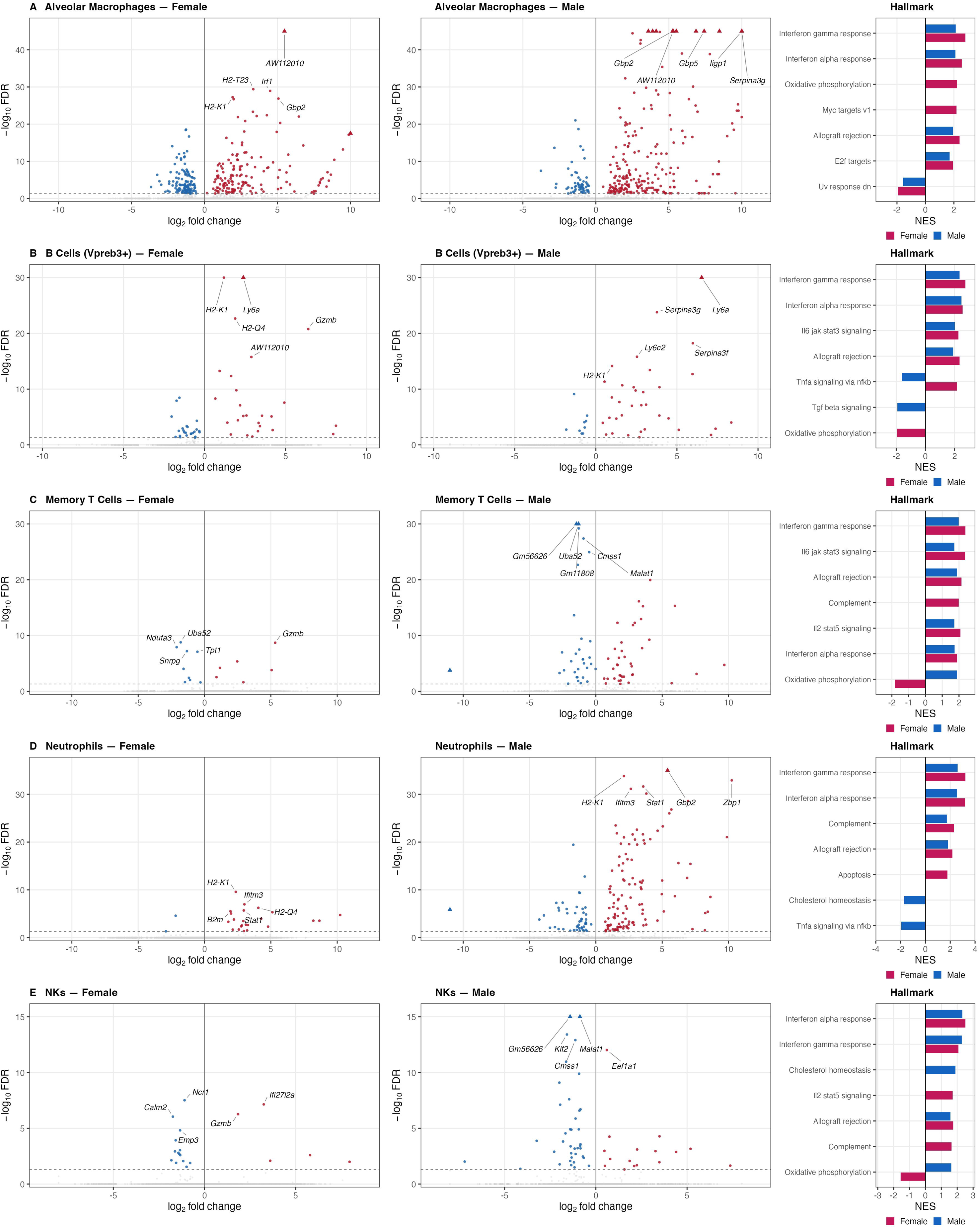
Cell type-specific transcriptional responses to SEB. Differential expression and Hallmark gene set enrichment were performed within each of five populations with at least 30 cells in both libraries of a given sex, comparing SEB-treated animals with sex-matched vehicle controls. **(A)** Alveolar macrophages, **(B)** B cells, **(C)** memory T cells, **(D)** neutrophils, **(E)** NK cells. Left and center panels show volcano plots for female and male comparisons, respectively; points exceeding the significance and fold-change thresholds are colored, with red indicating increased and blue indicating decreased expression after SEB, and the ten most significant transcripts are labeled. Triangles denote points whose adjusted *P*-value exceeds the axis limit. Fold changes beyond approximately ±8 reflect transcripts detected in one group and absent from the other rather than a quantitative ratio. Right panels show normalized enrichment scores for Hallmark gene sets reaching FDR < 0.05 in either sex. Ribosomal protein, mitochondrially encoded, and hemoglobin genes were excluded from the gene universe and from the Hallmark gene sets prior to analysis (Section 2.6; Supplementary Table S6). Complete differential expression and enrichment results are provided in Supplementary Tables S4 and S5.

### 3.5 Cytokine and Alveolar Epithelial Responses to SEB

We measured cytokine responses at the protein and transcript level and examined alveolar injury by qPCR of stress-response, surfactant, and epithelial identity genes (Fig. 6). BALF IL-6 protein was significantly increased in SEB-treated males relative to both vehicle controls and SEB-treated females (Fig. 6A), whereas whole-lung *Il6* transcript showed the opposite pattern, rising in females compared to SEB-treated males (Fig. 6C). IFN-γ was elevated in both sexes at the protein and transcript level and was significantly higher in females by both measures (Fig. 6B, D). Given these differences between BALF IL-6 protein and whole-lung *Il6* transcript, alveolar IL-6 protein concentration may not directly reflect pulmonary transcription and may instead reflect differences in secretion or clearance.

**Figure 6.**
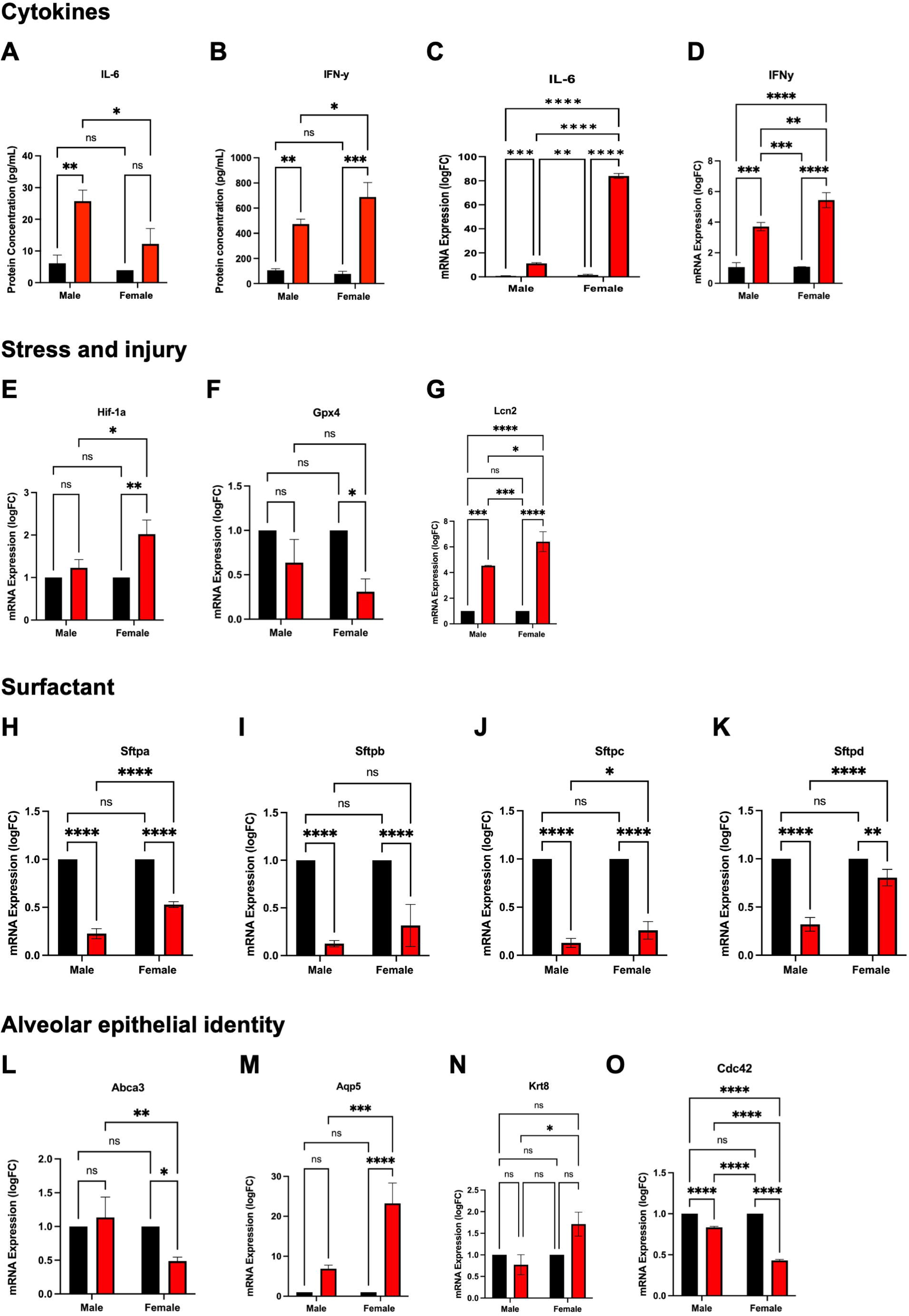
Cytokine, stress, and alveolar epithelial responses to SEB. Bronchoalveolar lavage fluid and whole lung tissue were collected 72 hours after SEB exposure from male and female mice and their sex-matched vehicle controls (n = 3 mice per group). **(A)** IL-6 and **(B)** IFN-γ protein concentrations in bronchoalveolar lavage fluid, measured by ELISA. **(C)** Whole-lung *Il6* and (**D)** *Ifng* transcripts. **(E–G)** Stress-response transcripts: **(E)** *Hif1a*, **(F)** *Gpx4*, and **(G)** *Lcn2*. **(H–K)** Surfactant protein transcripts: **(H)** *S*ftpa1, **(I)** *Sftpb*, **(J)** *Sftpc*, and **(K)** *Sftpd*. **(L–O)** Alveolar epithelial identity transcripts: **(L)** *Abca3*, **(M)** *Aqp5*, **(N)** *Krt8*, and **(O)** *Cdc42*. Transcript levels were determined by quantitative PCR using the 2^−ΔΔCt method, normalized to *Rpl13a* and expressed relative to the sex-matched vehicle control group. Data are presented as mean ± SEM. Statistical significance was determined by two-way ANOVA (sex × treatment) with Tukey’s correction for multiple comparisons. *p < 0.05, **p < 0.01, ***p < 0.001, ****p < 0.0001; ns, not significant.

SEB significantly increased *Hif1a*, a hypoxia-responsive transcription factor, in female lungs but not in males, and the difference between SEB-treated sexes was significant (Fig. 6E). *Gpx4*, which protects membrane phospholipids from peroxidation, was significantly reduced in SEB-treated females relative to sex-matched controls, with no significant difference in males (Fig. 6F). *Lcn2*, encoding the iron-sequestering acute-phase protein lipocalin-2, was induced in both sexes and significantly more so in females (Fig. 6G). The combination of increased *Hif1a* with reduced *Gpx4* and elevated sequestration describes an alveolar environment in females that is both hypoxic and less able to resolve lipid peroxides. Surfactant transcripts were reduced in SEB-treated animals of both sexes (Fig. 6H–K), however, the degree of reduction differed. *S*ftpa1, *Sftpc*, and *Sftpd* remained significantly higher in SEB-treated females than in SEB-treated males, while *Sftpb* did not differ between the sexes. These findings indicate that female lungs sustained less suppression of surfactant protein genes than males.

Markers of alveolar epithelial identity shifted in females only. *Abca3*, the lamellar body phospholipid transporter of type II alveolar cells, was significantly reduced in SEB-treated females relative to sex-matched controls, with no significant change in males (Fig. 6L). *Aqp5*, a canonical type I cell marker, showed the opposite direction, increasing significantly in females with no significant change in males (Fig. 6M). *Krt8*, which marks alveolar epithelial cells in a transitional state between type II and type I identity, was significantly higher in SEB-treated females than in SEB-treated males, although neither within-sex comparison against vehicle reached significance (Fig. 6N). *Cdc42*, a GTPase required to complete the type II to type I transition, was significantly reduced in both sexes and significantly further in females (Fig. 6O).

Overall, *Hif1a*, *Gpx4*, *Abca3*, and *Aqp5* were dysregulated in SEB-treated females relative to sex-matched controls, with no significant changes in males. Females also showed reduced *Abca3*, increased *Aqp5* and *Krt8, and* decreased *dc42*. This phenotype is consistent with alveolar epithelial cells entering a transitional state. This loss of lamellar body lipid transport occurred alongside relatively preserved surfactant protein transcription, a combination expected to yield surfactant protein that is inadequately loaded with phospholipid. Direct measurement of surfactant composition and surface tension, along with co-staining for KRT8, AQP5, and SFTPC, would be needed to determine whether surfactant function and epithelial transition are affected, as these transcript data suggest.

### 3.6 Diseased Male and Female Lungs Activate Different BALF Metabolomic Pathways

Untargeted metabolomics (n=3/group/sex) of BALF was conducted to analyze metabolic signatures in SEB-induced ARDS between males and females (Fig. 7). The magnitude of the metabolic response differed between the sexes. In injured females, 282 features differed significantly from sex-matched vehicle controls after FDR correction (Supplementary Table S7A), whereas no individual metabolites reached statistical significance in the male comparisons (Supplementary Table S7B). However, when comparing VEH-treated males and females, only one metabolite, hexuronic acid/ascorbate, was significantly different after FDR correction, and it was elevated in females (Supplementary Table S7D). This reveals that the differences that we observe in SEB-treated males and females are associated with disease. Hierarchical clustering of differentially abundant metabolites separated the sexes completely, with 24 out of the top 25 metabolites being elevated in females (Fig. 7A), and principal component analysis confirmed this separation (Fig. 7B). SEB-treated females had increased concentrations of arachidonic acid and 1-arachidonoylglycerophosphoinositol, polyunsaturated fatty acids (C22:6, C18:2), tryptophan, histidine, and the gut-produced metabolite indoxyl sulfate. This enrichment of PUFAS in females coincides with the observed expression of Alox15, since PUFAS are the substrates that this enzyme oxygenates (22–24) (Fig.3A). Glutathione was one of only three metabolites elevated in SEB-treated males compared to SEB-treated females (Fig. 7A). Metabolites of the glutathione cycle, including cysteinylglycine, nonophthalmic acid, and glutamine, were also dysregulated in female BALF.

**Figure 7.**
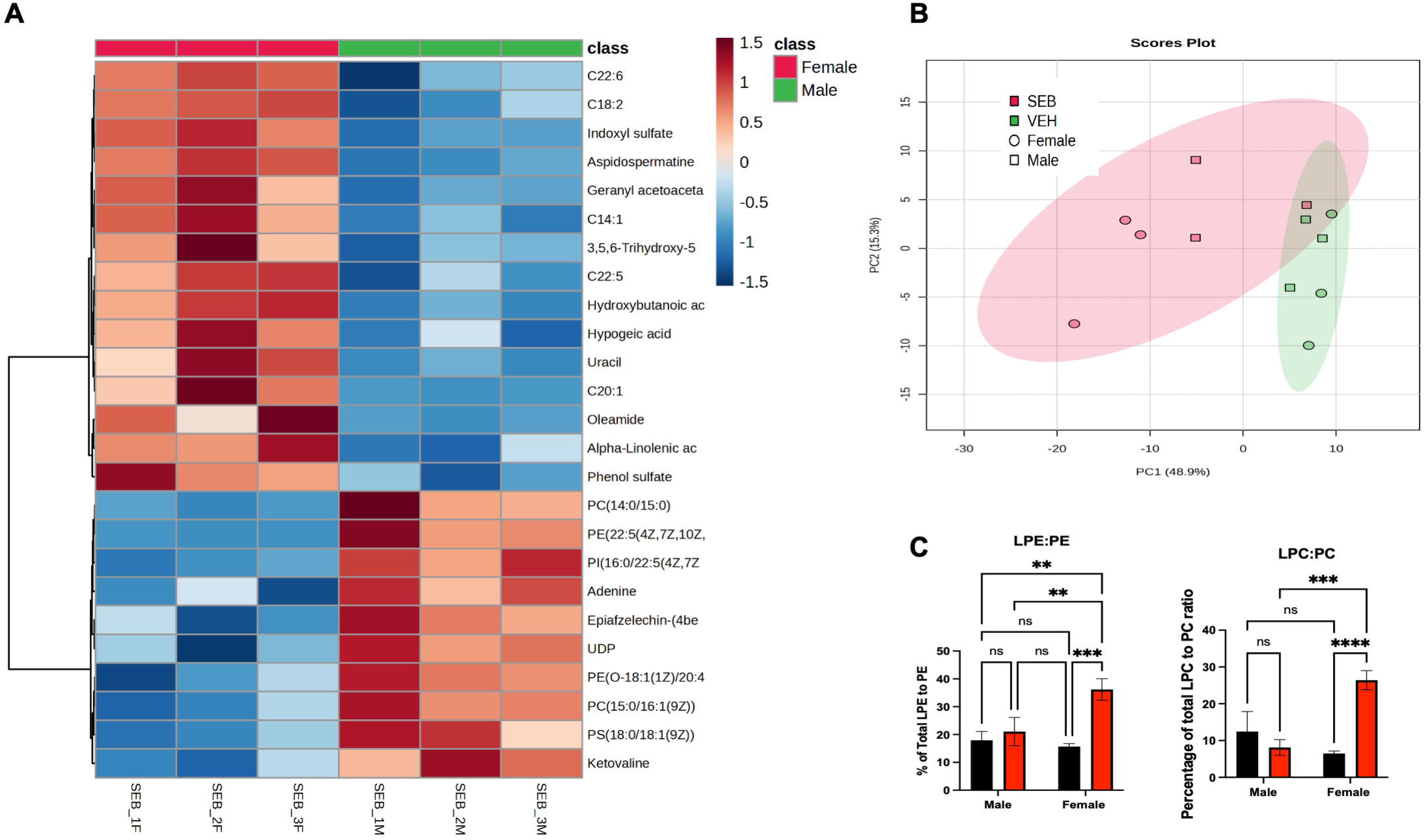
BALF metabolic signatures diverge by sex in SEB-induced ARDS. Untargeted LC-MS metabolomics was performed on bronchoalveolar lavage fluid collected 72 hours after SEB exposure from male and female mice and their sex-matched vehicle controls (n = 3 per sex per treatment group). **(A)** Hierarchical clustering of the most differentially abundant metabolites between SEB-treated males and females. **(B)** Principal component analysis of all detected features, colored by sex and treatment. **(C,D)** Lysophospholipid-to-phospholipid ratios, calculated from summed LC-MS intensities. Features were compared between groups with Benjamini–Hochberg correction and were considered significantly different at an adjusted *p*-value below 0.05. In panel **(C)**, data are presented as mean ± SEM and compared by two-way ANOVA (sex × treatment) with Tukey’s correction; *p < 0.05, **p < 0.01, ***p < 0.001. Lysophospholipid-to-phospholipid ratios are relative rather than molar measurements. Complete comparisons are provided in Supplementary Table S7A (SEB females versus vehicle females), S7B (SEB males versus vehicle males), S7C (SEB females versus SEB males), and S7D (vehicle females versus vehicle males).

An accumulation of lysophospholipid species was observed in diseased females, including LysoPE (0:0/18:1), LysoPE(0:0/20:0), LysoPE(0:0/24:6), and LysoPC(15:0). The lysophospholipid-to-phospholipid ratios, calculated from the summed LC-MS intensities, were significantly elevated in diseased females relative to both VEH controls and SEB-treated males, with no significant change observed in either ratio in males (Fig. 7C,D). These ratios reflect the paired products of phospholipase A2 activity, which hydrolyzes phospholipids leading to a free fatty acid and a lysophospholipid (25, 26). However, this enzyme was not directly measured in our study. Pathway enrichment analysis of diseased mice compared with their sex-matched controls revealed distinct profiles (Supplementary Fig. S4A-B). Arachidonic acid metabolism was the top enriched pathway in SEB-treated females, followed by glycerophospholipid metabolism, pyrimidine metabolism, and alpha-linolenic acid metabolism (Supplementary Fig. S4A). In SEB-treated males, retinol metabolism was the most enriched pathway, followed by glycolysis/gluconeogenesis, valine, leucine, and isoleucine biosynthesis, and pyruvate metabolism (Supplementary Fig. S4B). The BALF metabolite composition shows that males and females activate distinct pathways in response to SEB.

### 3.7 Flow Cytometry Confirms Sex-Dependent Changes in Pulmonary Myeloid Populations During SEB-Induced ARDS

To confirm the compositional shifts seen in the single-cell data across individual animals, we analyzed lung single-cell suspensions from vehicle- and SEB-treated mice by flow cytometry, counting viable cells in each lung before staining so that frequencies and absolute numbers could be derived from the same sample. Male and female cohorts were acquired in separate runs, so comparisons were made within each sex; per-animal values for every population are provided in Supplementary Table S9. Both sexes recruited neutrophils and monocyte-derived macrophages. Neutrophils (Ly6G^+^Ly6C□) rose from 5.8% to 14.3% of CD45^+^ leukocytes in females (p = 0.007) and from 3.4% to 10.3% in males, a shift that did not reach significance by frequency alone (p = 0.061) but was significant in both sexes as absolute numbers per lung (Fig. 8A–C). SiglecF^−^macrophages (CD68^+^CD11b^+^), representing the monocyte-derived compartment, expanded from 7.4% to 12.1% of CD45^+^ cells in females (p = 0.007) and from 2.1% to 11.0% in males (p < 0.001), corresponding to an increase in absolute number in both sexes (Fig. 8D–F). These findings therefore agree with the recruitment inferred from the single-cell data. For resident alveolar macrophages (SiglecF^+^CD11c^+^), as a proportion of CD45^+^leukocytes, the population fell sharply in both sexes, from 3.7% to 0.5% in females (p = 0.026) and from 17.4% to 2.3% in males (p = 0.040) (Fig. 8G-H). In absolute cell counts, only males lost cells (p = 0.039), whereas the number of resident cells in females was unchanged (p = 0.99) (Fig. 8I). We further assessed monocyte-derived macrophages to distinguish differences in activation states (Supplementary Fig. S3). In both sexes, most recruited macrophages co-expressed CD80 and CD206 after SEB exposure, rising from 62.3% to 89.1% in females and from 52.8% to 71.0% in males, and all four populations defined by these two markers increased in absolute number per lung.

**Figure 8.**
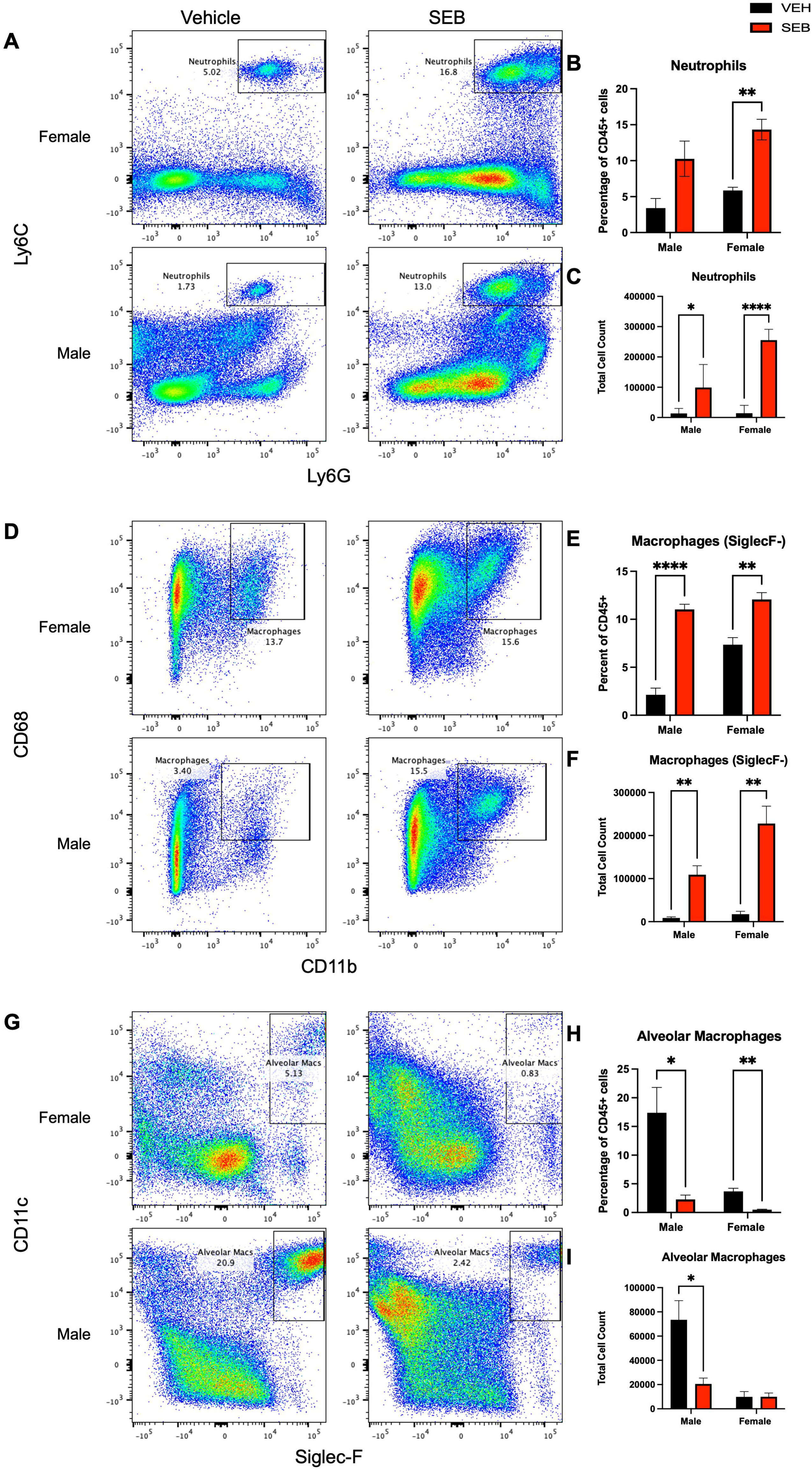
Flow cytometry confirms the myeloid compositional shift. Lung single-cell suspensions from vehicle- and SEB-treated mice were analyzed at 72 hours. **(A, D, G)** Representative plots from one animal per group; vehicle left, SEB right, female upper row, male lower row. **(A)** Neutrophils (Ly6G^+^Ly6C□) within CD45^+^ leukocytes. **(D)** Macrophages (CD68^+^CD11b^+^) within the SiglecF^−^ fraction. **(G)** Alveolar macrophages (SiglecF^+^CD11c^+^) within the Ly6G^−^ fraction. Frequencies shown on the plots are percentages of the immediate parent gate. **(B, C)** Neutrophils as a percentage of CD45^+^ leukocytes and as absolute cells per lung. **(E, F)** SiglecF^−^ macrophages, the same two measures. **(H, I)** Alveolar macrophages, the same two measures; the population decreases as a proportion of CD45^+^ leukocytes in both SEB-treated sexes **(H)** but absolute number only decreases in males **(I)**. n = 3 female vehicle, 4 female SEB, 4 male vehicle and 4 male SEB mice; bars show mean ± SEM. Male and female cohorts were acquired in separate runs; comparisons are made within each sex by unpaired two-tailed Welch t-test. *p < 0.05, **p < 0.01, ***p < 0.001, ****p < 0.0001.Per-animal values are provided in Supplementary Table S9.

## 4 Discussion

Males and females exposed to SEB-induced ARDS experienced similar disease physiology. Both SEB-treated sexes lost significant body weight compared with their respective sex-matched vehicle controls, with increased Penh and decreased breathing rate. However, no differences were observed between the sexes at this timepoint (Figs. 1B-E). Only alveolar-capillary permeability demonstrated a physiological difference; it rose significantly in females but not in males (Fig. 1F). On the transcriptional level, both sexes produced thousands of differentially expressed genes in response to SEB exposure, and all 32 Hallmark gene sets that were significantly enriched relative to vehicle were common to both sexes, with interferon gamma and interferon alpha responses being the highest enriched in each (Fig. 3C). In terms of the five pulmonary populations studied via single-cell RNA-sequencing, both sexes displayed the same interferon-stimulated program as the dominant gene signature (Fig. 5). The differences between the sexes did not relate to whether the lungs elicited an inflammatory response, but rather how the response is regulated. A direct comparison of SEB-treated males and females revealed eighteen differentially enriched Hallmark gene sets; seventeen of those were enriched in males and included proliferative and metabolic programs, whereas inflammatory response was the only gene set enriched in females (Fig. 3D). Within the BALF metabolome, females accumulated polyunsaturated fatty acids and lysophospholipids in the airspace while having depleted glutathione, whereas males maintained phospholipid and glutathione levels and instead engaged retinol and carbohydrate metabolism (Fig. 7). These data describe two lungs having the same inflammatory response, but differing in lipid handling and epithelial states.

### 4.1 Relevance to Human ARDS

Mortality in human ARDS is approximately 40% (3, 27, 28), and this condition can be classified into two molecular subphenotypes (hyperinflammatory and hypoinflammatory) by clustering plasma inflammatory biomarkers, which differ in mortality and response to therapy (20, 29). The hyperinflammatory subset is characterized by elevated levels of IL-6, IL-8 and soluble TNF receptor-1 and has a mortality that is approximately twice that of the hypoinflammatory (20, 29). These phenotypes are not defined by sex; however, respiratory function measurements showing similar physiology at 72 hours in our mouse model of ARDS can be considered in the context of these subsets. We observed an interferon-effector, glucocorticoid-responsive phenotype in males and an inflammatory, lipid-dysregulated phenotype in females. Among hospitalized COVID-19 patients, males, on average, had higher levels of innate immune cytokines, including IL-8 and IL-18, and more non-classical monocytes than females, whereas females, on average, had higher levels of T cell activation. The absence of a strong T cell response was associated with increased risk of clinical deterioration in male patients but not in female patients (7–9). In the LUNG SAFE cohort of 2,377 patients with ARDS, overall hospital mortality was identical between the sexes at 40.2%. However, among patients with severe confirmed ARDS, female sex was associated with higher mortality (odds ratio for male versus female 0.35, 95% CI 0.14–0.83) (31). Our data indicate that although the magnitude of the inflammatory cascade in ARDS is comparable between the sexes, the metabolic and epithelial responses differ.

### 4.2 Turnover of the alveolar macrophage population

SEB exposure caused a major shift, in which alveolar macrophages decreased from 15.5% (females) to 4.5% (recovered cells) and from 34.4% (males) to 3.7%, and interstitial macrophages decreased similarly. However, monocyte-derived macrophages increased from less than 1% of recovered cells in both vehicle groups to ∼30% in both SEB-treated groups. This cellular turnover is a characteristic feature of acute lung injury. Resident alveolar macrophages are replaced by recruited monocytes upon endotoxin challenge (30). During acute lung injury, monocyte-derived alveolar macrophages induce resident alveolar macrophage death via TNF-α (31). Despite this replacement, the two populations remain transcriptionally and functionally distinct, with monocyte-derived macrophages driving fibrosis in experimental models, whereas tissue-resident alveolar macrophages do not (32). Macrophage-specific deletion of *Pparg* leads to foamy, lipid-laden alveolar macrophages with decreased *Abcg1* expression, deficient cholesterol efflux, and increased cholesterol and phospholipid in both macrophages and bronchoalveolar lavage fluid (33). This transcriptional pattern is consistent with female alveolar epithelial cells entering a transitional state under hypoxia signaling, with decreased expression of a transcript required to complete the transition. This would need to be confirmed by co-staining for KRT8, AQP5, SFTPC with lineage tracing. A transcript-level signature in whole-lung RNA cannot establish the state of individual cells. *Abca3* transports phospholipid into the lamellar body and depletion of *Abca3* leads to surfactant that is deficient in phospholipid, regardless of surfactant protein abundance (57). Surfactant transcripts were decreased in both sexes, but interestingly *S*ftpa1, *Sftpc,* and *Sftpd* were still significantly higher in SEB-treated females than in males. We would expect surfactant from females to have relatively preserved surfactant protein transcription, but decreased transport of lipid into the lamellar body. This would result in surfactant protein inadequately loaded with phospholipid. Surfactant from ARDS patients is deficient in phospholipid content and altered in composition, impairing surface tension (58). The biophysical consequence is dependent on the lipid component rather than the protein. This hypothesis would need to be tested by directly measuring surfactant composition.

### 4.3 Male Phenotype - Interferon Effector and Glucocorticoids

Males showed prominent interferon effector gene expression, with bulk sequencing showing induction of guanylate binding proteins *Gbp8, Gbp10*, Th1-recruiting cytokines *Cxcl9*, *Cxcl10*, and antigen presentation genes *H2-T23* and *Tap1* (Fig. 3B). These are STAT1-dependent effectors of cell-autonomous immunity (59). CXCL9 and CXCL10 recruit Th1 and cytotoxic T cells via CXCR3 (60). This is consistent with the expected T cell-driven response to a superantigen. Single-cell analysis localized a substantial portion of this signature to neutrophils, with induction of *Stat1*, *Ifitm3*, *Gbp2,* and Zbp1 (Fig. 5D). IFN-γ was significantly higher in females at both the protein and transcript levels (Fig. 6B, 6D). However, the downstream effector signature was more prominent in males. This response can be interpreted in two ways. The difference may lie downstream of cytokine production, at the level of receptor expression or signal transduction. Alternatively, the divergence may indicate different inflammatory phases of the same cascade. IFN-γ rises before the genes it induces, and those genes remain elevated after the cytokine has fallen. A single 72-hour timepoint would capture males past the peak, with effector transcripts still elevated and cytokine already declining, and females still within it. The interferon gamma response gene set was strongly enriched in both sexes across all five populations examined, with no sex differences. In alveolar macrophages, 46 and 62 individual genes were significant in females and males, respectively, in the leading edge. This includes *Gbp2-Gbp5*, *Irf1*, *Irf7, Irf9*, *Stat1*, Stat2, the immunoproteasome subunits *Psmb8*, Psmb9, *Psmb10*, and the antigen presentation genes *Tap1*, *B2m, Cd74, H2-Aa*. Thus, the interferon response to SEB is a shared host response, rather than a site of sexual dimorphism. The difference in effector transcript abundance detected in whole lung between sexes is more likely to reflect differences in cellular composition than differences in the program itself.

Males showed greater glucocorticoid signaling; specifically, *Tsc22d3,* which encodes the glucocorticoid-induced leucine zipper GILZ, was significantly induced in males (log_2_FC = +1.19, p□□□= 1.0 × 10□□), but not in females, with a significant sex x treatment interaction (p□□□= 0.006). *Fkbp5*, another glucocorticoid-responsive transcript, was also induced. GILZ inhibits NF-κB and AP-1 and mediates a substantial component of the anti-inflammatory action of glucocorticoids (61, 62). Combined with the observation that male neutrophils decreased expression of the immediate-early transcripts *Fos*, *Atf3*, *Dusp1, and Nfkbia*, this suggests greater endogenous glucocorticoid tone in males at 72 hours. We cannot determine from this data whether this is a constitutive difference in the hypothalamic-pituitary-adrenal axis, or a difference in stage of the response.

### 4.4 Timing vs Mechanism

Many of the differences described above manifest as significant changes in females, without corresponding changes in males. This raises the possibility that we are observing a single phenotype at different phases, rather than two distinct phenotypes. Several observations support the hypothesis that the SEB-treated sexes are in different disease states. First, BALF protein concentration showed opposite trajectories, decreasing in males from 6 to 72 hours and increasing in females from 6 to 72 hours (Fig. 1F). Second, in a separate cohort followed to 192 hours, both sexes recovered respiratory function. However, males stabilized ∼48 hours earlier. Enhanced pause and pause decreased significantly by 144 hours in males, but not until 192 hours in females (Fig. 2). Third, the greater glucocorticoid signaling and decreased immediate early gene expression in male neutrophils are consistent with a lung further along in resolution. In this context, the lack of significant changes in males likely reflects a return toward baseline, rather than a lack of response. Our data do not indicate that male lungs were unaffected. However, not all observations can be explained by timing alone. If females were simply further from resolution at 72 hours, we would expect surfactant transcription to be more suppressed in females than males. Instead, *S*ftpa1, *Sftp*c, and *Sftpd* were significantly higher in SEB-treated females (Fig. 6H-K). Combined with the decreased expression of *Abca3* observed only in females, this suggests that the sexes differ in both the extent of progression and the specific components of the alveolar response affected. In males, transcriptional suppression of surfactant protein is predominant, while in females, lipid packaging and epithelial identity are disrupted. The differences observed cannot be attributed to timing alone, since only one metabolite differs between vehicle-treated males and females. This suggests the divergence reflects the disease state rather than a true difference at a single time point. To definitively distinguish between these possibilities, we would need to perform molecular profiling at multiple time points.

### 4.5 Limitations

Single-cell RNA sequencing was performed on pooled lung tissue from three animals per sex and treatment group, with one library per group. Sex is confounded with library, sequencing depth, and preparation batch. To mitigate the depth component, we downsampled counts via binomial thinning. We limited comparisons to SEB-treated animals vs sex-matched vehicle controls. Thus, the sex comparison is made between two within-sex contrasts, rather than directly between libraries. Pooling precludes assessment of inter-animal variability. We are making comparisons at the level of individual cells, rather than biological replicates. Cell type proportions are subject to the same confounding, so we cannot distinguish differences in dissociation or capture efficiency from cell type proportions. We also observed that a substantial portion of the most significantly differentially expressed genes in the lymphocyte populations were ribosomal protein and mitochondrially encoded transcripts in both sexes. This was not due to sequencing depth, as it was comparable across libraries after thinning. This reflects the compositional shift that accompanies lymphocyte activation. Because several Hallmark gene sets are enriched for these transcripts, this bias propagated into the enrichment analysis. We therefore excluded ribosomal, mitochondrial, and hemoglobin genes from the Hallmark gene sets. The effect of this exclusion is in Supplementary Table S6. Metabolomic analyses were performed on three animals per sex and treatment group and identified metabolites by mass matching, without confirmation against authentic standards. Most features matched more than one candidate compound. We calculated lysophospholipid-to-phospholipid ratios from summed LC-MS intensities, which are relative rather than molar measurements. We detected pro-inflammatory oxylipins in the lavage fluid, but not with statistical significance. Accurate quantification of lipid hydroperoxides would require more sensitive methods than those used here. We did not measure free iron or lipid peroxidation directly, so these data describe conditions that favor lipid peroxidation without demonstrating that it occurred. We also did not measure phospholipase A_2_ activity, and the accumulation of lysophospholipid species may therefore reflect impaired clearance rather than increased generation. Enhanced pause and pause are dimensionless indices derived from the shape of the expiratory airflow waveform in unrestrained animals, not direct measurements of airway resistance. Because the resolution cohorts included no vehicle-treated animals, we cannot establish whether either sex returned fully to baseline. Finally, SEB binds MHC class II and activates T cells independently of TLR4, and the C3H/HeJ background used here carries a *Tlr4* mutation. Our findings therefore describe a superantigen-driven model of ARDS, which may not extend to injury initiated by endotoxin or direct epithelial damage.

### 4.6 Conclusion

Male and female mice developed comparable physiological disease following SEB exposure. They activated the same core interferon-driven inflammatory cascades across the whole lung and in every cell population examined. What separated them was the context in which that response was executed. In female lungs, polyunsaturated fatty acids and lysophospholipids accumulated in the alveolar airspace. Glutathione was depleted, and *Gpx4* was decreased. There was also decreased *Abca3,* and a transcriptional signature of incomplete alveolar epithelial transition. In male lungs, phospholipid and glutathione were preserved. Proliferative and metabolic transcriptional pathways were engaged. There was greater glucocorticoid signaling. Respiratory function recovered about 48 hours earlier. Thus, our findings indicate that sex differences in ARDS may lie less in the magnitude of the inflammatory response and more in alveolar lipid handling, antioxidant capacity, and epithelial repair. These processes are candidates for sex stratified investigation in human disease.

## 6 Acknowledgments

The author gratefully acknowledges the Department of Microbiology and Immunology and the Instrumentation Research Facility (IRF) at the University of South Carolina School of Medicine for providing a supportive academic environment and access to equipment used in this manuscript.

## 8 Generative AI Statement

The author(s) declare that no Generative AI was used in the creation of this manuscript.

## 9 Data Availability Statement

Both bulk and single-cell RNA sequencing data that were produced in this experiment are being deposited into the NCBI Gene Expression Omnibus. Accession numbers will be provided upon assignment. The metabolomics feature tables and differential expression data sets are provided in the Supplementary Material.

